# Post-encoding hippocampal-targeted transcranial temporal interference stimulation alleviates forgetting of object-location associations

**DOI:** 10.64898/2026.12.09.767731

**Authors:** Yinshang Wu, Fangzhou Lou, Xinyi Yang, Zhiwei Zheng, Qing He, Peng Zhang

**Affiliations:** State key laboratory of Cognitive Sciences and Mental Health, Institute of Biophysics, Chinese Academy of Sciences, 100101, Beijing, China; Sorbonne University, 4 Place Jussieu, Paris, 75005, Île-de-France, France; Beijing Forestry University, 35 Qinghua East Road, Haidian District, 100083, Beijing, China; University of Birmingham, Edgbaston, Birmingham, B15 2TT, West Midlands, United Kingdom; State key laboratory of Cognitive Sciences and Mental Health, Institute of Psychology, Chinese Academy of Sciences, 100101, Beijing, China; Department of Psychology, University of Chinese Academy of Sciences, 101408, Beijing, China

## Abstract

**Background:** The post-encoding wakeful period is a critical window for memory consolidation, yet whether hippocampal-targeted transcranial temporal interference stimulation (tTIS) applied during this period can modulate episodic memory retention, and whether its effects depend on stimulation envelope frequency, remains unknown.

**Objective:** We investigated whether post-encoding hippocampal tTIS alleviates forgetting of object-location associations and whether its effects are envelope-frequency-specific.

**Methods:** In a single-blind, sham-controlled, between-participants study, ninety healthy young adults (19–30 years; 30 per group) learned 160 object-location associations across 40 scenes and then received 30-min tTIS targeting the left hippocampus at 6 Hz (theta band; 2000-Hz and 2006-Hz carriers), 40 Hz (gamma band; 2000-Hz and 2040-Hz carriers), or sham stimulation during quiet wakeful rest. Delayed recall was assessed 5.5 hours after stimulation terminated (6 hours after completion of encoding).

**Results:** Baseline encoding performance was comparable across all three groups. All participants showed forgetting over the delay. However, compared with sham, both active tTIS groups exhibited significantly better retention: they forgot less (smaller accuracy decline) and their spatial memory was more precise (smaller increase in spatial error). Notably, the two active conditions did not differ from each other, providing no evidence for envelope frequency-specific effects.

**Conclusion:** Hippocampal tTIS delivered immediately after encoding alleviates forgetting of object-location associations irrespective of envelope frequency. These findings identify the post-encoding wakeful period as a promising intervention window for preserving episodic memory, with implications for counteracting memory decline in aging and neurodegenerative disease.

## 1. Introduction

Transcranial temporal interference stimulation (tTIS) is a novel brain stimulation technique that can non-invasively target deep brain structures (e.g., the hippocampus) without impacting superficial structures, by delivering two weak high-frequency carrier currents (typically in the kHz range) with a small frequency difference that produces a low-frequency amplitude envelope [1]. Because neuronal membranes act as low-pass filters and because ion-channel dynamics mediate nonlinear demodulation of high-frequency electric fields [1, 2], neurons located where the two high-frequency fields constructively interfere are selectively responsive to the resulting amplitude-modulated beat frequency, whereas off-target superficial cortical tissue exposed primarily to unmodulated kHz currents remains largely unaffected. Owing to this physical selectivity, tTIS has attracted increasing attention for its powerful potential to modulate deep-brain activity and associated cognitive functions. For instance, tTIS has been shown to promote hippocampal neurogenesis in an in vivo mouse model of Alzheimer’s disease [3] and reduce craving in people with substance use disorders [4]. In humans, noninvasive theta-burst tTIS targeting the striatum has also been demonstrated to enhance striatal neural activity and improve motor skill learning [5]. Together, these findings highlight the potential of tTIS as a promising approach improving cognitive functions by modulating deep-brain activity.

Hippocampus-dependent episodic memory plays a fundamental role in everyday life by enabling individuals to remember personally experienced events and their associated contexts, such as where they parked their car [6]. Critically, the hippocampus supports the rapid binding of disparate elements—such as objects, spatial coordinates, and temporal contexts—into coherent relational representations [6]. However, this essential cognitive function is particularly vulnerable to aging and neurodegenerative diseases, with its decline potentially compromising daily functioning and quality of life [7]. Indeed, episodic memory impairment is among the earliest and most debilitating cognitive hallmarks of normal cognitive aging and Alzheimer’s disease, closely linked to structural and functional alterations in the medial temporal lobe and connected cortical networks [7]. Therefore, preserving episodic memory and mitigating its decline are of considerable practical importance.

Previous research has found that theta-tTIS targeting the left hippocampus during encoding enhanced episodic memory performance in humans [8]. Of note, episodic memory involves multiple processing stages: in addition to encoding, consolidation and retrieval are also involved. Consolidation is the vital stage that transforms the fragile, interference-susceptible trace formed during encoding into long-term storage [9, 10]. According to systems consolidation frameworks, newly acquired episodic memories initially depend on hippocampal–neocortical interactions before undergoing gradual reorganization that stabilizes cortical representations for long-term retention [10]. This process begins during post-encoding wakefulness and continues during sleep, providing distinct opportunities for interventions aimed at strengthening memory retention [9]. Accumulating evidence from both animal and human research underscores the functional importance of this early wakeful window: hippocampal sharp wave-ripples and awake neuronal replay occur spontaneously during post-learning wakeful rest [6, 11], and enhanced post-encoding functional connectivity between the hippocampus and neocortical regions predicts subsequent associative memory performance [12]. To date, studies investigating the effects of tTIS on episodic memory have primarily applied stimulation during encoding or sleep [4, 8, 13], leaving the post-encoding wakeful consolidation period poorly understood. Whether hippocampal tTIS delivered during this period can enhance episodic memory retention, and whether its effects depend on the stimulation envelope frequency, therefore remain important open questions.

Addressing the potential role of envelope frequency is particularly relevant given the prominent involvement of specific neural oscillations in episodic memory and hippocampal-cortical communication. In human electrophysiological and intracranial recording studies, theta (∼4–8 Hz) and gamma (∼30–80 Hz) oscillations have both been implicated in episodic memory encoding, retrieval, and network synchronization [14]. Furthermore, theoretical and empirical models propose that theta and gamma rhythms interact via cross-frequency coupling to organize multiple memory representations in an ordered manner [15], while oscillatory synchronization and desynchronization across frequency bands may serve complementary computational roles during episodic memory processing [16]. Because tTIS allows independent manipulation of the amplitude-modulation envelope frequency while keeping the high-frequency carrier currents in the kHz range, comparing theta-band (6 Hz) and gamma-band (40 Hz) post-encoding stimulation offers a direct behavioral test of whether modulating the hippocampus at distinct oscillatory frequencies produces differential effects on wakeful memory retention.

To this end, we applied hippocampal tTIS during post-encoding wakeful period and examined its effects on subsequent associative memory retention using a single-blind, sham-controlled, between-participants design (Figure 1A). Ninety young healthy adults were recruited. Participants first completed an object–location associative learning task [17], wherein they learned four object locations in each of 40 scenes and recollected locations of objects by dragging the objects to their memorized positions using a mouse (Figure 1B). Immediately after learning, participants received tTIS targeting the left hippocampus at an envelope frequency of 6 Hz (2000-Hz and 2006-Hz carrier frequencies; theta band) or 40 Hz (2000-Hz and 2040-Hz carrier frequencies; gamma band), or sham stimulation (Figure 1C). Active stimulation lasted 30 minutes, with ramp-up and ramp-down at the beginning and end (30 s each, 60 s in total). Sham stimulation included ramp-up/ramp-down only at the beginning and end, with no sustained current in between. The delayed test took place 5.5 hours after stimulation terminated (6 hours after completion of encoding). We tested the hypothesis that post-learning stimulation would enhance memory retention relative to sham, and further examined whether this effect was envelope frequency-specific.

**Figure 1.**
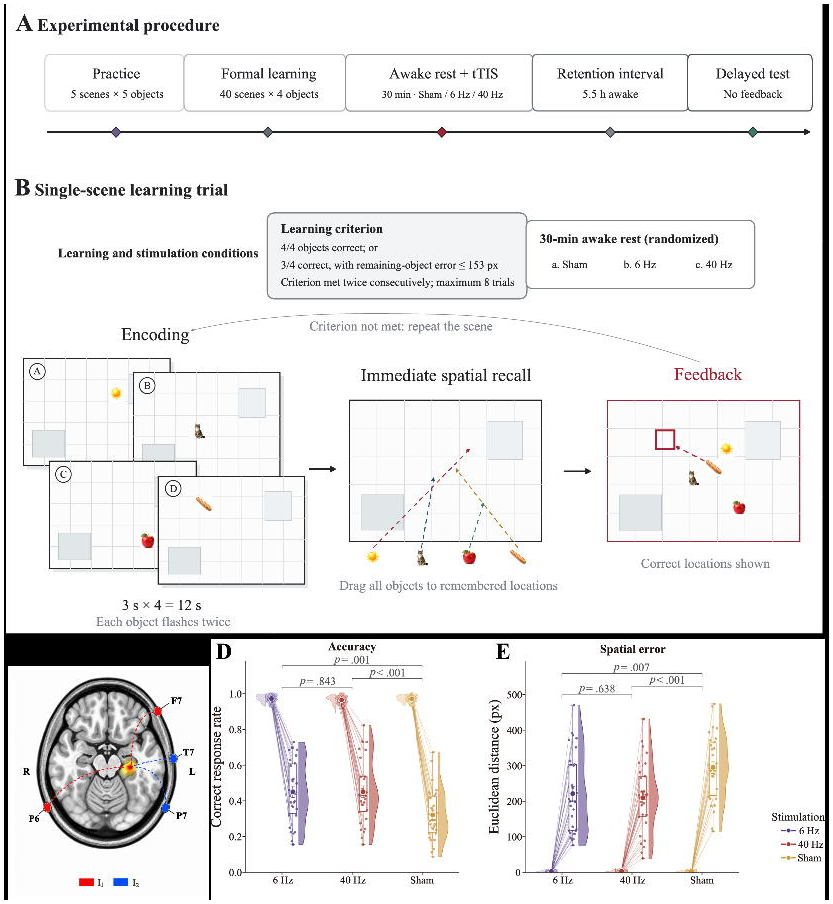
Experimental procedure, single-trial illustration, electrode montage, and main results. (A) Experimental procedure. Participants finished a short practice session to familiarize themselves with the object-location learning task. They then completed the formal task, i.e., encoding phase. Immediately after learning, participants received tTIS at an envelope frequency of 6 Hz, 40 Hz, or sham stimulation, during a 30-min post-encoding wakeful rest period. A delayed test was executed 5.5 h after brain stimulation terminated (6 h after completion of encoding). During the interval between tTIS and the test session, participants were instructed to remain awake and refrain from physical exercise. (B) Object-location learning procedure. Participants learned four object locations in each of 40 scenes and recollected object locations by dragging the objects to their memorized positions using a mouse. Learning continued until a predefined criterion was met on two consecutive trials with feedback, with a maximum of eight trials per scene. No feedback was provided in the delayed test. Two measures, i.e., accuracy and spatial error, were calculated based on the final trial of each scene in both the encoding and delayed test sessions. Accuracy was the percentage of objects placed back in their original grid cells. Accuracy decline was calculated by subtracting delayed-test accuracy from end-of-encoding accuracy, with the difference expressed in percentage points (*Accuracy_decline = Correct_encoding − Correct_delayed*). Spatial error was the average straight-line distance (Euclidean distance) between the centers of the reported and original cells. The increase in spatial error was calculated by subtracting end-of-encoding error from delayed-test error, in pixels (*Spatial Error_increase = EuclidDist_delayed − EuclidDist_encoding*). Note: the grid is only shown for illustration and was not visible to participants in the virtual environment during the experiment. (C) Schematic illustration of the electrode montage and intended left hippocampal target. Red (I1) and blue (I2) indicate the P6–F7 and P7–T7 electrode pairs. The dashed lines and highlighted region are illustrative only and do not depict the simulated electric-field distribution. The mean TI envelope amplitude within the target ROI was approximately 2.07 times the mean across all gray matter (0.155 vs. 0.075 V/m). For more details, see Supplementary Figure S3. (D) Memory accuracy at the end of encoding and at delayed testing in different stimulation conditions. (E) Spatial error at the end of encoding and at delayed testing in different stimulation conditions.

## 2. Method

### 2.1 Participants

A total of 90 healthy adults aged 19–30 years (mean age: 23.28 years; SD: 2.93 years; 64 females, 26 males) took part in the study. Participants were randomly assigned to 6 Hz tTIS, 40 Hz tTIS, or sham stimulation, with 30 participants in each group (Table 1).

**Table 1.** Demographic information of participants.

| Group | Sample size | Female/Male | Mean age (SD) | Age range |
|---|---|---|---|---|
| 6 Hz | 30 | 20/10 | 22.90 (2.90) | 19–30 |
| 40 Hz | 30 | 19/11 | 23.27 (3.19) | 19–30 |
| Sham | 30 | 25/5 | 23.67 (2.71) | 19–29 |
| Overall | 90 | 64/26 | 23.28 (2.93) | 19–30 |

All participants were screened for contraindications to non-invasive brain stimulation and signed written informed consent before performing the behavioral task, following procedures established in previous studies [18]. Exclusion criteria included: (1) failure to complete the study or follow task instructions, (2) substantial difficulty using the mouse or keyboard, and (3) technical problems that made the data unusable. The study was approved by the local ethics committee (2025-IRBH-005) and conducted in accordance with applicable ethical guidelines.

### 2.2 Experimental Design

The study adopted a single-blinded, sham-controlled, mixed design, with *stimulation condition* (6 Hz, 40 Hz, and sham) as the between-subjects factor and *test phase* (end of encoding and delayed test) as the within-subjects factor.

Participants learned the object–location associations first, then received a 30-min tTIS stimulation session immediately after learning, and finally completed a delayed test that began 5.5 hours after brain stimulation terminated (i.e., 6 hours after the completion of encoding, including the 30-minute stimulation period; Figure 1A). During the post-stimulation interval, participants were instructed to remain awake and avoid physical exercise; other activities were not restricted. Changes in accuracy and spatial error from the end of encoding to the delayed test were compared across stimulation conditions.

### 2.3 Apparatus and Stimuli

The task was programmed in MATLAB (R2018a, MathWorks, Natick, MA) using Psychtoolbox-3 and presented on an LCD screen (resolution: 1920 × 1080 pixels; frame rate: 120 Hz; width: 54.3 cm).

The scene and object images used in this study were generated by a generative artificial intelligence model (ChatGPT-5.4). The images depicted a range of indoor and outdoor environments, everyday objects, plants, animals, food, and natural elements such as stars, the moon, and clouds. The scene and object images had original resolutions of 1536 × 1024 and 1024 × 1024 pixels, respectively. During the experiment, each scene was displayed centrally at a resolution of 1512 × 1080 pixels and divided into an invisible grid of 14 columns and 10 rows, comprising 140 locations (108 × 108 pixels each; Figure 1B). The main task comprised 40 scenes, each paired with four objects, yielding a total of 160 object–location associations. Objects were broadly consistent with their respective scene contexts, whereas their target locations were randomly assigned and remained the same across the encoding and delayed test phases. The order of object presentation was identical in both encoding and test phases.

Participants used a mouse to drag objects to their remembered locations on the screen. The program recorded target coordinates, response coordinates, and response times.

### 2.4 Behavioral Task and Experimental Procedure

#### 2.4.1 Practice

Participants first completed a short practice session to familiarize themselves with the procedure and mouse controls. Practice comprised five simple scenes, each paired with five symbols of different shapes and colors. Each symbol was shown at a randomly assigned location for 3 seconds and then returned to the center of the screen. Participants dragged it to its remembered location and pressed the space bar to confirm. After an incorrect response, the correct location was briefly shown. Practice data were excluded from the analyses.

#### 2.4.2 Encoding

Each of the 40 scenes formed a separate learning block. On each learning trial, the four objects were shown sequentially at their target locations for 3 seconds each (12 seconds in total). Participants then dragged each object to its remembered location using a mouse. Responses were recorded before correct-location feedback was shown.

A trial met the learning criterion when all four objects were placed in their correct target grid locations, or when three were correct and the remaining object was less than 153 pixels from its target. Adjacent grid locations were 108 pixels apart horizontally and vertically, or approximately 153 pixels diagonally. The threshold therefore allowed the remaining object to be placed in an immediately adjacent location, including a diagonal neighbor. Participants were required to meet the learning criterion on two consecutive trials to complete a scene. An unsuccessful trial reset the consecutive-success count, and each scene was presented for a maximum of eight learning trials. If the criterion was not met within eight trials, learning for that scene was terminated, responses from the final trial were recorded, and the task automatically proceeded to the next scene. End-of-encoding performance was defined as performance on the final learning trial for each scene, before feedback, and is referred to as immediate-test performance throughout the study.

#### 2.4.3 Post-Encoding Stimulation

Immediately after encoding, participants received 6 Hz tTIS, 40 Hz tTIS, or sham stimulation during 30 minutes of quiet wakeful rest. Participants remained awake and at rest during the stimulation session and did not perform a cognitive task.

#### 2.4.4 Delayed Test

The delayed test began 6 hours after the completion of encoding, including the 30-minute stimulation period (i.e., 5.5 hours after stimulation terminated). Participants were instructed to remain awake throughout this interval and refrain from physical exercise. The same 40 scenes and 160 object–location associations were tested in the same order as at encoding. Participants dragged each object to its remembered location without feedback. Performance was compared with the final learning trial for each scene.

### 2.5 Transcranial Temporal Interference Stimulation (tTIS) Protocol

TIS intervention was administered using the NeuroPixar tES Pro device (Neuracle® Co., Ltd, Changzhou, China). TIS was delivered through two pairs of annular silver chloride (AgCl) powder electrodes, each with an outer diameter of 12 mm, an inner diameter of 6 mm, and a thickness of 1 mm. Based on the international 10–20 EEG system, the electrode pairs were placed at P6–F7 and P7–T7 to target the left hippocampus (Figure 1C), with currents of 830 μA (0.83 mA) and 1000 μA (1.00 mA) (peak to zero) for the corresponding electrode pairs, respectively.

Carrier frequencies were 2000 and 2006 Hz in the 6 Hz condition (theta band), and 2000 and 2040 Hz in the 40 Hz condition (gamma band). Both active conditions lasted 30 minutes, with a 30-second ramp-up at the start and a 30-second ramp-down at the end (60 s total ramp duration). Sham stimulation used the same montage, and current was ramped up and down at the beginning and end of the session to mimic stimulation-related sensations, with no sustained current in between. The impedance of each electrode was maintained below 10 kΩ during stimulation.

### 2.6 Electric Field Modeling

To verify the expected spatial distribution of the stimulation field, we modeled the P6–F7 and P7–T7 electrode montage targeting the left hippocampus (Figure 1C) with currents of 0.83 and 1.00 mA.

First, the electrode montage was optimized using TI-Toolbox (version 2.3.0) [19] and SimNIBS (version 4.6.0) [20] using a head model of an Asian volunteer. The optimization used the leadfield-free framework in SimNIBS, which applies differential evolution to search for electrode positions [21]. Then the selected montage was evaluated on the Ernie head model using finite element simulations (Supplementary Figures S3 and S4).

A spherical region of interest (ROI), 10 mm in radius, was centered at MNI coordinates (−26, −19, −17), in the left hippocampus. The analysis was restricted to gray matter and used the maximum TI envelope modulation amplitude (TI_max). Within the ROI, the mean amplitude was 0.155 V/m and the maximum was 0.258 V/m. The averaged electric field across all gray matter of the whole brain was 0.075 V/m, giving an ROI-to-gray-matter mean ratio of 2.07. These estimates describe the modeled electric field; they do not demonstrate hippocampal neuronal engagement or regional specificity.

### 2.7 Subjective Sensations and Blinding Assessment

At the end of the experiment, all participants reported the sensations experienced during stimulation and indicated which kind of brain stimulation they believed they had received. Brain stimulation belief was rated from 1 (*definitely active*) to 5 (*definitely sham*), with 3 indicating uncertainty, and ratings were compared across groups using a Kruskal–Wallis test. Ratings of 1 or 2 were classified as active guesses, and ratings of 4 or 5 as sham guesses. Group-specific Bang blinding indices [22] were calculated as the difference between the proportions of correct and incorrect guesses, with uncertain responses included in the denominator. Approximate 95% confidence intervals used a normal approximation, scoring correct, incorrect, and uncertain guesses as +1, −1, and 0, respectively.

### 2.8 Behavioral Measures and Statistical Analysis

The number of learning attempts and encoding errors were recorded for each scene and averaged across scenes for each participant to compare learning performance across groups.

The primary outcomes were accuracy and spatial error, calculated based on the final trial of each scene in both the encoding and delayed test sessions. Accuracy was defined as the percentage (proportion) of objects placed back in their original correct target grid locations. Spatial error was calculated as the average straight-line Euclidean distance (in pixels) between the centers of the selected (reported) and original target grid locations, with smaller values indicating greater spatial precision.

To quantify memory retention over the delay, accuracy decline was calculated by subtracting delayed-test accuracy from end-of-encoding accuracy, expressed in percentage points (*Accuracy_decline = Correct_encoding − Correct_delayed*). Spatial error increase was calculated by subtracting end-of-encoding error from delayed-test error, in pixels (*Spatial Error_increase = EuclidDist_delayed − EuclidDist_encoding*). Positive values therefore indicated poorer memory retention (greater forgetting) on both measures.

Data processing and statistical analysis were performed using Python (version 3.13.3, with pandas and NumPy) and JASP (version 0.99.0) [23]. One-way analysis of variance (ANOVA) was conducted for each of the two primary retention variables (accuracy decline and spatial error increase), as well as baseline encoding measures, with *stimulation condition* (6 Hz, 40 Hz, or sham) as the between-subjects factor. Pairwise comparisons used two-sided Student’s independent-samples *t*-tests. To account for multiple comparisons across pairwise group contrasts, *p*-values were additionally corrected using Holm’s method (reported alongside uncorrected *t*-test *p*-values). Effect sizes are reported as partial eta squared (ηp²) for ANOVAs and the absolute value of Cohen’s *d* (|*d*|) for pairwise comparisons.

## 3. Results

### 3.1 Baseline Encoding Performance Across Stimulation Groups

Before stimulation, all three groups showed high levels of accuracy, with no significant difference observed between groups regarding the number of trials required for learning (mean attempts per scene: 6 Hz, 2.525 ± 0.357; 40 Hz, 2.637 ± 0.465; sham, 2.598 ± 0.322), the number of encoding errors (mean errors per scene: 6 Hz, 0.393 ± 0.239; 40 Hz, 0.476 ± 0.322; sham, 0.450 ± 0.235), or final encoding performance (final accuracy: 6 Hz, 97.42 ± 1.88%; 40 Hz, 96.67 ± 2.46%; sham, 97.27 ± 1.82%; final spatial error: 6 Hz, 2.82 ± 2.04 px; 40 Hz, 3.68 ± 2.79 px; sham, 3.01 ± 2.04 px; all *p*s ≥ .176; Table 2; Supplementary Figure S1). This indicates that participants in each stimulation condition had a comparable level of task performance during the initial encoding phase prior to receiving tTIS or sham stimulation.

**Table 2.** Memory performance measures across stimulation groups.

| Measure | 6 Hz (*n* = 30) | 40 Hz (*n* = 30) | Sham (*n* = 30) |
|---|---|---|---|
| Accuracy at encoding (%) | 97.42 ± 1.88 | 96.67 ± 2.46 | 97.27 ± 1.82 |
| Accuracy at delayed test (%) | 45.27 ± 17.41 | 45.38 ± 18.00 | 32.17 ± 14.28 |
| Accuracy decline (percentage points) | 52.15 ± 16.19 | 51.29 ± 17.04 | 65.10 ± 13.62 |
| Spatial error at encoding (px) | 2.82 ± 2.04 | 3.68 ± 2.79 | 3.01 ± 2.04 |
| Spatial error at delayed test (px) | 222.80 ± 110.95 | 211.08 ± 96.98 | 296.48 ± 93.35 |
| Spatial error increase (px) | 219.98 ± 109.72 | 207.39 ± 96.33 | 293.47 ± 92.74 |
| Mean number of encoding attempts | 2.525 ± 0.357 | 2.637 ± 0.465 | 2.598 ± 0.322 |
| Mean number of encoding errors | 0.393 ± 0.239 | 0.476 ± 0.322 | 0.450 ± 0.235 |

*Note*. Values are participant-level means ± SD. Accuracy decline is expressed in percentage points. Spatial error and spatial error increase are expressed in pixels. Encoding attempts and errors are averages per scene, not total counts.

### 3.2 Post-Encoding Hippocampal tTIS Effects on Delayed Memory Retention

In the delayed test, all participants showed some forgetting, as reflected in both task accuracy (percentage of objects correctly relocated: 6 Hz, 45.27 ± 17.41%; 40 Hz, 45.38 ± 18.00%; sham, 32.17 ± 14.28%) and spatial error (distance between the reported and original locations: 6 Hz, 222.80 ± 110.95 px; 40 Hz, 211.08 ± 96.98 px; sham, 296.48 ± 93.35 px; Table 2). Crucially, one-way ANOVAs demonstrated that the extent of decline in accuracy (*F*(2, 87) = 7.31, *p* = .001, ηp² = .144) and the increase in spatial error (*F*(2, 87) = 6.50, *p* = .002, ηp² = .130) were significantly modulated by stimulation condition (Table 3; Supplementary Figure S2).

**Table 3.**
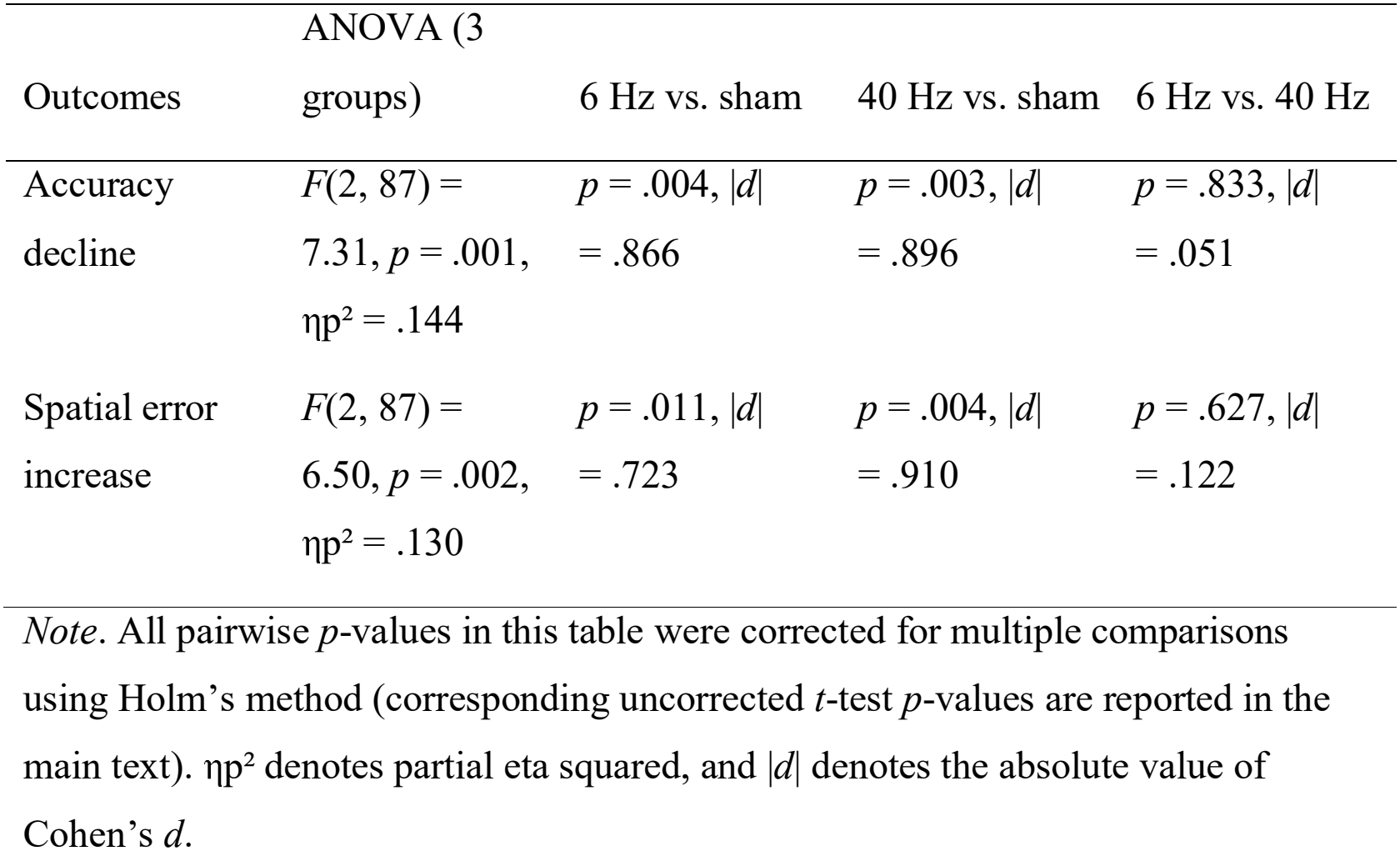
Group comparisons of accuracy decline and spatial error increment.

| Outcomes | ANOVA (3 groups) | 6 Hz vs. sham | 40 Hz vs. sham | 6 Hz vs. 40 Hz |
|---|---|---|---|---|
| Accuracy decline | *F*(2, 87) = 7.31, *p* = .001, ηp<sup>2</sup> = .144 | *p* = .004, \|*d*\| = .866 | *p* = .003, \|*d*\| = .896 | *p* = .833, \|*d*\| = .051 |
| Spatial error increase | *F*(2, 87) = 6.50, *p* = .002, ηp<sup>2</sup> = .130 | *p* = .011, \|*d*\| = .723 | *p* = .004, \|*d*\| = .910 | *p* = .627, \|*d*\| = .122 |

*Note*. All pairwise *p*-values in this table were corrected for multiple comparisons using Holm’s method (corresponding uncorrected *t*-test *p*-values are reported in the main text). ηp<sup>2</sup> denotes partial eta squared, and \|*d*\| denotes the absolute value of Cohen’s *d*.

Further pairwise analyses revealed that the decline in accuracy was smaller in both the 6 Hz condition (52.15 ± 16.19 percentage points; *t*(58) = −3.36, uncorrected *p* = .001, *p*_Holm = .004, |*d*| = .866) and the 40 Hz condition (51.29 ± 17.04 percentage points; *t*(58) = −3.47, uncorrected *p* < .001, *p*_Holm = .003, |*d*| = .896), compared with the sham condition (65.10 ± 13.62 percentage points; Figure 1D). Furthermore, the increase in spatial error was smaller in the 6 Hz condition (219.98 ± 109.72 px; *t*(58) = −2.80, uncorrected *p* = .007, *p*_Holm = .011, |*d*| = .723) and in the 40 Hz condition (207.39 ± 96.33 px; *t*(58) = −3.53, uncorrected *p* < .001, *p*_Holm = .004, |*d*| = .910) than in the sham condition (293.47 ± 92.74 px; Figure 1E). These results indicated that active hippocampus tTIS alleviates forgetting of object–location associative memory.

Moreover, there was no significant difference between the two active stimulation conditions (accuracy decline: uncorrected *p* = .843, *p*_Holm = .833, |*d*| = .051; spatial error increase: uncorrected *p* = .638, *p*_Holm = .627, |*d*| = .122), providing no evidence for envelope frequency-specific modulation between 6 Hz and 40 Hz stimulation.

### 3.3 Subjective Sensations and Blinding

Participants’ rating scores of stimulation belief did not differ significantly across the three groups, *H*(2) = 2.052, *p* = .358. Bang blinding indices were 0.167 for 6 Hz, 0.133 for 40 Hz, and 0.067 for sham; the corresponding approximate 95% confidence intervals were [−0.168, 0.501], [−0.196, 0.463], and [−0.253, 0.386] (Table 4). Although all confidence intervals included zero, they were wide, so these results do not establish successful blinding.

**Table 4.** Participants’ rating of stimulation condition and blinding indices across stimulation groups.

| Response or summary | 6 Hz (*n* = 30) | 40 Hz (*n* = 30) | Sham (*n* = 30) |
|---|---|---|---|
| Definitely active | 7 (23.3%) | 10 (33.3%) | 4 (13.3%) |
| Probably active | 9 (30.0%) | 5 (16.7%) | 7 (23.3%) |
| Uncertain | 3 (10.0%) | 4 (13.3%) | 6 (20.0%) |
| Probably sham | 10 (33.3%) | 4 (13.3%) | 7 (23.3%) |
| Definitely sham | 1 (3.3%) | 7 (23.3%) | 6 (20.0%) |
| Correct guess | 16 (53.3%) | 15 (50.0%) | 13 (43.3%) |
| Incorrect guess | 11 (36.7%) | 11 (36.7%) | 11 (36.7%) |
| Bang blinding index | 0.167 | 0.133 | 0.067 |
| Approximate 95% CI | −0.168 to 0.501 | −0.196 to 0.463 | −0.253 to 0.386 |

*Note*. Values are *n* (%) except for the Bang index and its confidence interval. All percentages use 30 valid responses per group. Correct guesses are active guesses in the active groups and sham guesses in the sham group. Uncertain responses are included in the denominator of the Bang index.

## 4. Discussion

### 4.1 Post-Encoding Wakeful Consolidation as an Effective Window for Hippocampal tTIS

Here, all groups performed comparably before stimulation and showed some forgetting after the six-hour delay. However, participants receiving active stimulation targeting the left hippocampus immediately after encoding exhibited better retention of object-location associations. Specifically, both active tTIS groups exhibited substantially smaller accuracy declines and smaller increases in spatial error than the sham group, with medium-to-large effect sizes across both retention metrics. These findings highlight the post-encoding wakeful period as a vital window for consolidation, and indicate that hippocampus-targeted tTIS can alleviate forgetting by modifying brain activity involved in memory consolidation during wakefulness.

Whereas prior human tTIS work demonstrated that hippocampal stimulation applied *during* encoding improves subsequent episodic memory [8] and emerging studies have explored tTIS during sleep [13], the present study extends this line of inquiry by isolating the immediate post-encoding wakeful rest window. Because stimulation commenced only after all 40 scene blocks had been encoded—and baseline learning attempts, encoding errors, immediate accuracy, and immediate spatial error did not differ across groups—the observed retention benefits cannot be attributed to differences in initial acquisition or online encoding strategies. Instead, the behavioral advantage aligns with contemporary systems consolidation accounts [9, 10], which propose that nascent episodic traces remain labile after learning and depend on post-encoding offline hippocampal–neocortical dialogue for stabilization. In both rodents and humans, wakeful rest following learning supports hippocampal sharp wave-ripples and awake replay [6, 11], persistent hippocampal–cortical functional coupling [12], and awake reactivation of cortical memory traces that predicts subsequent retrieval [17]. Applying tTIS during this early wakeful consolidation phase may therefore support or facilitate the stabilization of newly formed object–location representations against time-dependent forgetting over the subsequent hours, although direct neurophysiological evidence is needed to confirm the underlying neural mechanisms.

### 4.2 Absence of Envelope Frequency Specificity Between 6 Hz and 40 Hz

In the present study, although both theta– and gamma-tTIS groups showed better memory retention than the sham group, we observed no evidence of envelope frequency-specific effects of left hippocampal tTIS. Pairwise comparisons between the 6 Hz and 40 Hz conditions yielded negligible effect sizes for both accuracy decline (|*d*| = .051) and spatial error increase (|*d*| = .122), indicating virtually indistinguishable behavioral retention across the two active frequencies. Our results were consistent with current literature [1, 16], which shows that both the neural oscillatory mechanisms of awake consolidation and the modulatory effects of tTIS remain controversial.

Several neurobiological and biophysical considerations may help contextualize this lack of frequency dissociation. On the one hand, both theta and gamma oscillations are integrally involved in episodic memory processing and hippocampo-cortical interactions, and rather than operating in strict isolation, theta and gamma activities frequently co-occur and interact through cross-frequency coupling [14, 15]. Moreover, episodic memory engages complex patterns of low-frequency desynchronization and high-frequency synchronization across cortical and medial temporal networks [16], meaning that externally driving either theta (6 Hz) or gamma (40 Hz) envelopes in the left hippocampus during wakeful rest could converge on comparable net stabilization of memory traces. On the other hand, biophysical modeling of tTIS indicates that neural responses to temporally interfering kHz fields are governed by nonlinear ion-channel-mediated demodulation rather than simple passive membrane filtering [2], and it remains possible that overlapping network-level excitability shifts or carrier-related effects contributed similarly across the two low-frequency envelope conditions.

### 4.3 Methodological Limitations and Future Directions

Alternatively, the null results regarding envelope frequency specificity—as well as mechanistic interpretations of the overall active-versus-sham benefit—may be attributable to several methodological limitations. First, the standard (non-individualized) montage may have reduced precise targeting of hippocampal subfields. Although our optimization and finite element simulations using TI-Toolbox and SimNIBS yielded an ROI-to-gray-matter mean ratio of 2.07 in the left hippocampus, individual variations in cranial anatomy and brain morphology were not accounted for by individualized head modeling. Importantly, as noted in our field modeling evaluation, these simulated electric field estimates describe modeled field distributions and do not demonstrate hippocampal neuronal engagement or regional specificity. Future work employing participant-specific structural MRI-guided optimization will be critical to maximize focal targeting.

Second, the absence of concurrent neurophysiological recording, particularly from the hippocampus, leaves the neurophysiological effects of tTIS unconfirmed. Without simultaneous fMRI, intracranial EEG, or scalp EEG/MEG measures during or after stimulation, it remains unknown whether 6 Hz and 40 Hz tTIS entrained distinct oscillatory dynamics, modulated sharp wave-ripples or awake replay, or altered hippocampal–neocortical functional connectivity. Combining post-encoding tTIS with neuroimaging or electrophysiological recordings will be essential to verify target engagement and establish causal links between neural modulation and reduced forgetting.

Third, we did not test higher frequencies (e.g., 130 Hz), so envelope frequency-specific modulatory effects may have been missed. Exploring a broader range of envelope frequencies—including higher frequencies used in deep brain stimulation paradigms as well as theta-burst stimulation patterns shown to modulate deep structures in humans [5]—alongside control stimulation over non-hippocampal targets will help determine the boundary conditions and frequency tuning of post-encoding tTIS effects.

Fourth, several procedural factors warrant consideration when interpreting the findings. Regarding participant blinding, although stimulation belief ratings did not differ significantly across groups (*p* = .358), the Bang blinding indices exhibited wide 95% confidence intervals that included zero; consequently, these results do not establish successful blinding, and subtle differences in subjective sensations cannot be definitively ruled out. In addition, during the 5.5-hour post-stimulation interval, participants were instructed to remain awake and avoid physical exercise, but their remaining daily activities were unrestricted, which could have introduced unmeasured inter-individual variability in waking interference or consolidation. Finally, our sample consisted exclusively of healthy young adults (aged 19–30 years) and assessed retention at a single 6-hour post-encoding delay; whether similar benefits extend to longer retention intervals (e.g., 24 hours or days following sleep) or to older adults and clinical populations remains to be tested.

### 4.4 Translational Implications and Conclusion

Nevertheless, the present study provides guidance for the translational application of tTIS in preserving memory and alleviating memory decline in aging and neurodegenerative diseases, while also deepening our understanding of the neural mechanisms underlying memory consolidation. Because episodic memory— particularly associative and spatial-contextual memory—is highly susceptible to deterioration in normal aging and Alzheimer’s disease [7], identifying a non-invasive stimulation protocol that can be administered safely during a 30-minute post-learning wakeful rest period offers an appealing and practical intervention strategy. Coupled with emerging preclinical evidence that tTIS can promote hippocampal neurogenesis in Alzheimer’s disease models [3] and clinical evidence supporting its efficacy in modulating deep-brain circuits [4, 8], the present findings motivate future longitudinal, neuroimaging-informed, and patient-oriented trials to evaluate whether post-encoding hippocampal tTIS can durably counteract episodic memory forgetting.

## Supporting information

Supplementary Results

## Acknowledgements

This study is supported by the National Natural Science Foundation of China (32400880 to Q. H., and 32571252 to Z.Z.).

## Declaration of Generative AI Use

During the preparation of this manuscript, the authors used ChatGPT (GPT-5.4) and DeepSeek (DeepSeek-V4.1-Flash) to assist with language editing and grammar checking. After using these large language models, the authors reviewed and revised the content as needed and take full responsibility for the content of this paper.

