## Supplementary Results for "Post-encoding hippocampal-targeted transcranial temporal interference stimulation alleviates forgetting of object-location associations"

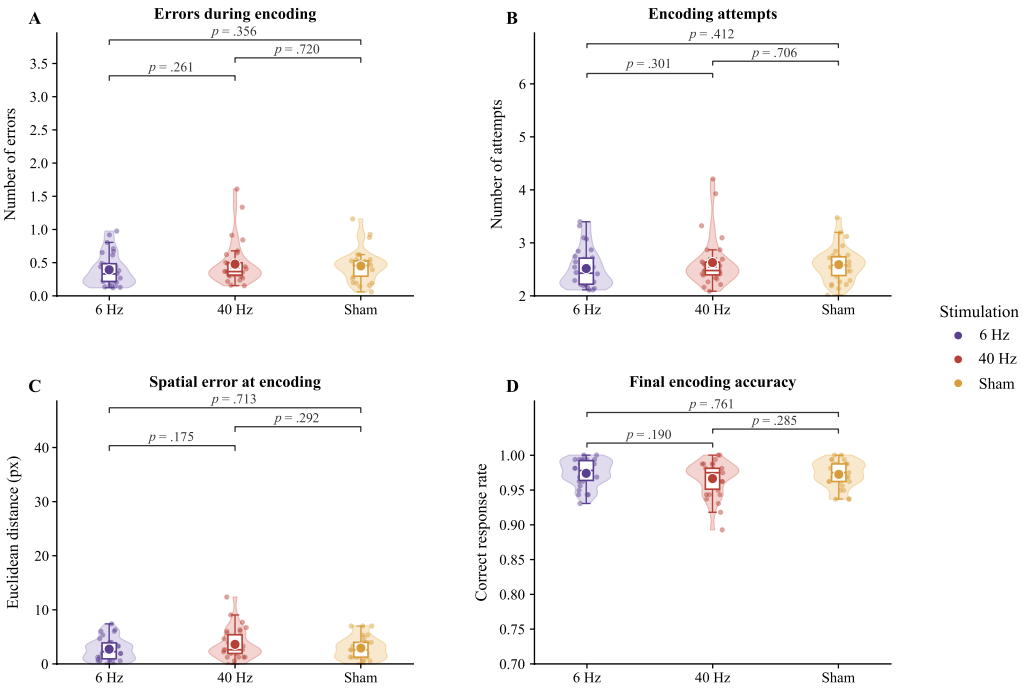

Figure S1. Encoding performance across stimulation groups. Panels A–D show encoding errors, learning attempts, spatial error, and final encoding accuracy, respectively.

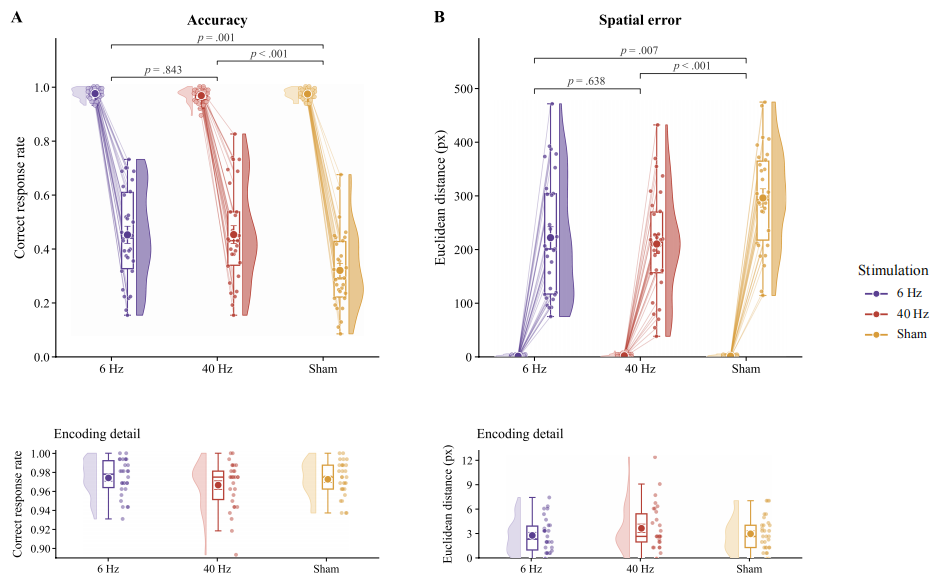

Figure S2. Accuracy and spatial error at encoding and the delayed test across stimulation groups. Panels A and B show accuracy and spatial error, respectively. The lower panel shows encoding performance on an expanded scale. The indicated *p* values represent between-group comparisons of changes from encoding to the delayed test, using two-sided Student independent-samples *t* tests.

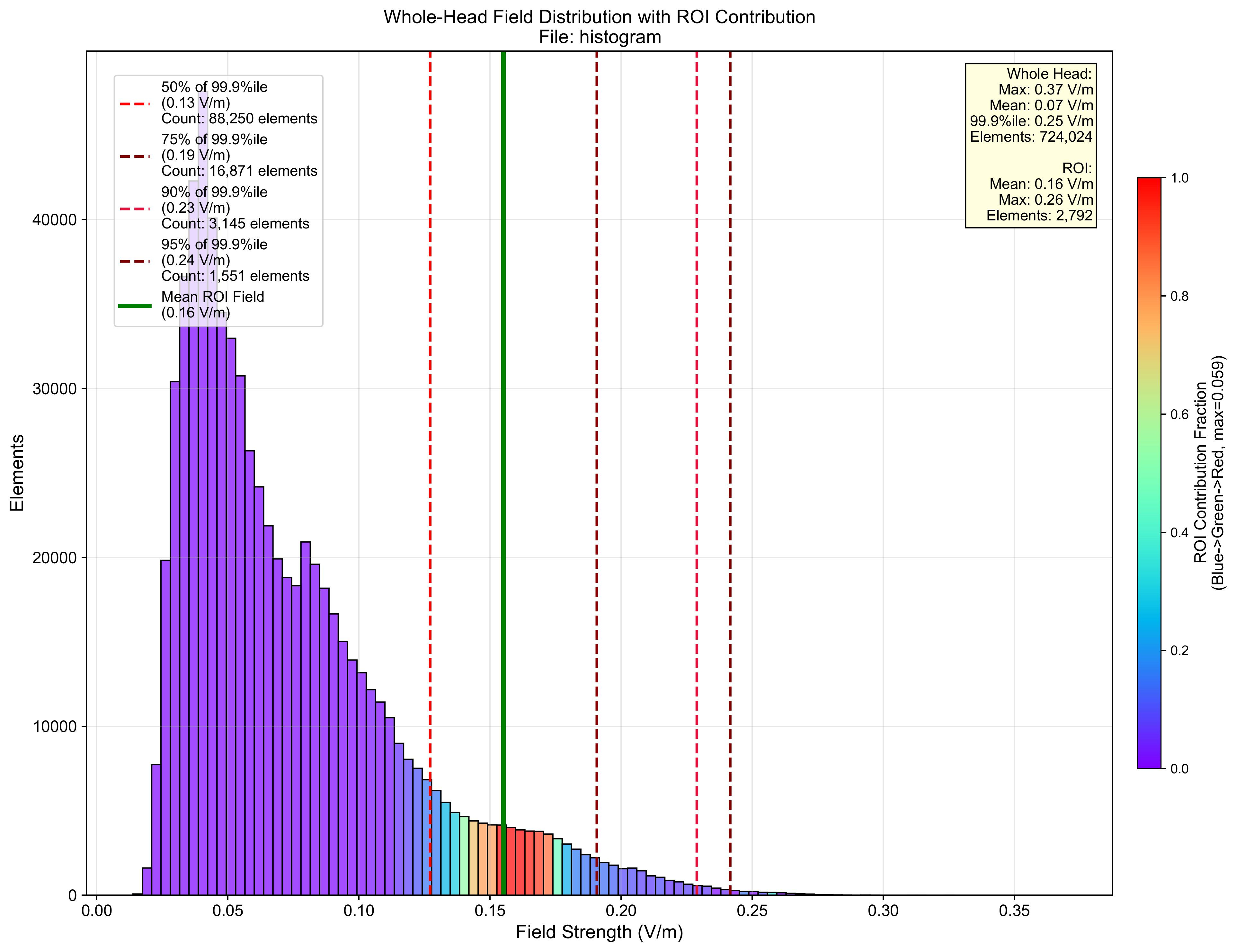

Figure S3. Simulated TI electric field distribution in whole-brain gray matter. The green line marks the mean amplitude in the left hippocampal ROI, which was 2.07 times the mean of the whole-brain gray matter.

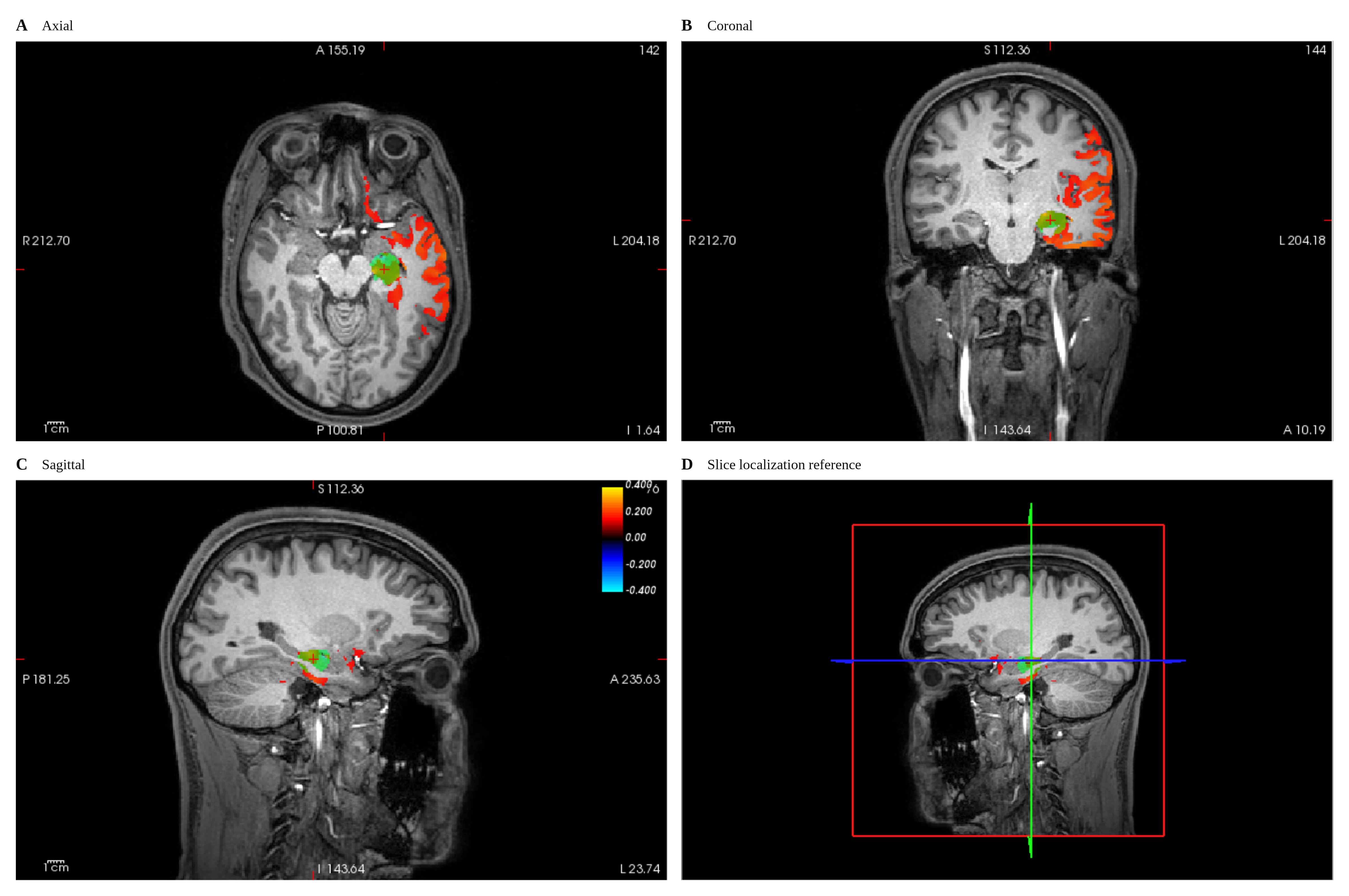

Figure S4. Simulated localization of the left hippocampal target for transcranial temporal interference stimulation (tTIS) using TI-Toolbox. (A–C) Axial, coronal, and sagittal MRI views, respectively, showing the target region of interest (ROI) in green. (D) Slice-localization reference view, with colored lines indicating the orientations of the anatomical planes.
